# Cognitive engagement and psychological well-being predict cognitive functioning across the lifespan: quantifying shared variance with multimodal MRI and age

**DOI:** 10.64898/2026.12.10.773086

**Authors:** Kseniia Konopkina, Narun Pat

## Abstract

Maintaining cognitive health across adulthood has been linked to cognitive engagement and psychological well-being, yet their relative and combined contributions remain unclear. Using longitudinal data from 444 adults aged 21–96 years in the Dallas Lifespan Brain Study, we examined how well these measures predicted cognitive functioning, whether associations reflected between-person or within-person differences, and how much associated cognitive variance overlapped with multimodal MRI prediction. Combined measures predicted cognition moderately well (r =.50), explaining approximately 21% of cognitive variance. Cognitive engagement was a stronger predictor than psychological well-being alone (r =.48 vs .32), with perceived busyness, need for cognition, personal growth, and novel information-processing activities showing the strongest individual associations with cognition. Prediction primarily reflected stable differences between individuals (27.8%) rather than within-person change (3.6%). Commonality analyses showed that multimodal MRI captured 87.8% of the cognitive variance associated with the combined prediction, most of which was shared with age.

## Introduction

Maintaining a mentally engaged lifestyle is often proposed to support cognitive health across adulthood. Longitudinal studies and meta-analyses generally link participation in cognitively stimulating activities with higher cognitive functioning and lower subsequent risk of cognitive impairment or dementia, although associations vary across activities and cognitive outcomes (Opdebeeck et al., 2016; Wilson, 2002; Yates et al., 2016). Cognitive engagement, however, extends beyond leisure activities. It encompasses the demands and perceived busyness of everyday life, involvement in cognitively stimulating experiences, and an intrinsic tendency to engage in effortful thought (Cacioppo et al., 1984; Martin & Park, 2003). Greater perceived busyness has been associated with better performance across several cognitive domains (Festini et al., 2016), while need for cognition and participation in a wider variety of cognitive activities have been associated with later cognitive level or change (Baer et al., 2013). These findings suggest that cognitive functioning is related to a broader cognitive engagement profile involving environmental demands, cognitive activity, and motivation.

Psychological well-being may provide additional cognition-relevant information. Ryff’s model distinguishes six dimensions: autonomy, environmental mastery, personal growth, positive relations with others, purpose in life, and self-acceptance (Ryff, 1989). Other constructs include life satisfaction and self-concept clarity (Campbell et al., 1996; Diener et al., 1985). Purpose and meaning in life show relatively consistent associations with better cognitive functioning and a lower risk or later onset of cognitive impairment (Bell, Singham, Saunders, Buckman, et al., 2022; Bell, Singham, Saunders, John, et al., 2022; Howard et al., 2025; Sutin et al., 2021). Evidence for life satisfaction is less consistent, with some associations attenuating after accounting for depressive symptoms (Bell, Singham, Saunders, Buckman, et al., 2022). In a large lifespan cohort (Britton et al., 2026), all six Ryff dimensions were positively associated with cognition cross-sectionally, although prospective effects were relatively modest; personal growth and environmental mastery showed the clearest independent associations. Both domains thus appear to contain information relevant to cognitive functioning.

These domains may offer complementary perspectives on cognition. Cognitive engagement reflects how individuals interact with cognitively demanding environments, whereas psychological well-being reflects how they evaluate and experience their lives. However, relatively little work has directly compared their predictive utility or combined contribution. Most studies instead examine individual components in isolation.

Furthermore, existing evidence relies largely on within-sample associations rather than out-of-sample prediction. Associative analyses identify relationships among variables, whereas predictive approaches estimate cognitive functioning in individuals not involved in model development (Shmueli, 2010; Yarkoni & Westfall, 2017). Predictive performance may therefore provide a more realistic estimate of the strength and generalisability of these relationships. It may also identify which dimensions contribute most strongly to cognitive prediction.

Another question is whether these relationships reflect stable differences between individuals, changes within individuals over time, or both. Between-person associations capture enduring differences among people, whereas within-person associations indicate whether changes in an individual’s experiences correspond to cognitive changes (Curran & Bauer, 2011; Hamaker et al., 2015). Higher average well-being has been associated with higher average cognition, while within-person changes in well-being have predicted subsequent changes in cognition and vice versa (Pfund et al., 2025). Long-term declines in life satisfaction have similarly preceded declines in several cognitive domains (Zainal & Newman, 2022). Distinguishing these levels is therefore essential to determine whether cognitive engagement and well-being primarily predict stable cognitive differences or ongoing cognitive change.

An additional question is whether the predictive value of these measures overlaps with information captured by neuroimaging. Different MRI modalities provide complementary information about brain structure and function: structural MRI characterises brain morphology (Fischl, 2012), diffusion MRI indexes white-matter microstructure and structural connectivity (Basser et al., 1994; Cieslak et al., 2021), resting-state and task-based functional connectivity capture statistical dependencies in regional BOLD activity (Cole et al., 2014), and task-fMRI measures task-evoked BOLD changes (Kwong et al., 1992). Combining modalities can improve cognitive prediction relative to individual modalities (Rasero et al., 2021; Tetereva et al., 2025).

Previous findings make overlap between psychological well-being, cognitive engagement and neuroimaging predictors plausible. Life-course factors related to cognitive engagement, including education and occupational complexity, have been associated with brain morphology, white-matter organisation, metabolism, and functional connectivity (Arenaza-Urquijo et al., 2013; Kaup et al., 2018), while structural brain health and white-matter connectivity have statistically accounted for part of the association between broader lifestyle profiles and cognition (DeJong et al., 2024). Brain-derived cognitive predictions have also been associated with sociodemographic, psychological, genetic, and mental-health characteristics (Buianova et al., 2026; Pat et al., 2022). Nevertheless, how much cognitive variation associated with cognitive engagement and well-being is represented in multimodal MRI prediction remains unclear. Commonality analysis can address this question by partitioning explained cognitive variance into components unique to or shared among predictor sets (Lai et al., 2022; Nimon et al., 2008). Although this approach cannot establish causal mediation, it can quantify overlap in cognition-relevant information between cognitive engagement and well-being and neuroimaging.

Cognitive functioning and brain characteristics vary substantially across adulthood (Fjell & Walhovd, 2010; Oschwald et al., 2019; Park & Reuter-Lorenz, 2009; Salthouse, 2019), while cognitive engagement and psychological well-being also vary with age (Festini et al., 2019; Lau & Yang, 2025; Ryff, 1989). Shared variation among cognition, cognitive engagement, well-being, and MRI measures may partly reflect their associations with age.

Using longitudinal data from 444 adults aged 21–96 years in the Dallas Lifespan Brain Study (DLBS; Park et al., 2025), we addressed three aims. First, we quantified how well cognitive engagement and psychological well-being predicted cognitive functioning and identified the most informative dimensions. Second, we assessed how much associated cognitive variation was also captured by multimodal MRI predictions developed in our preceding study (Konopkina et al., 2026). Third, we estimated cognitive variance explained uniquely and jointly by psychological well-being and cognitive engagement measures, neuroimaging, and age (Figure 1).

**Figure 1.**
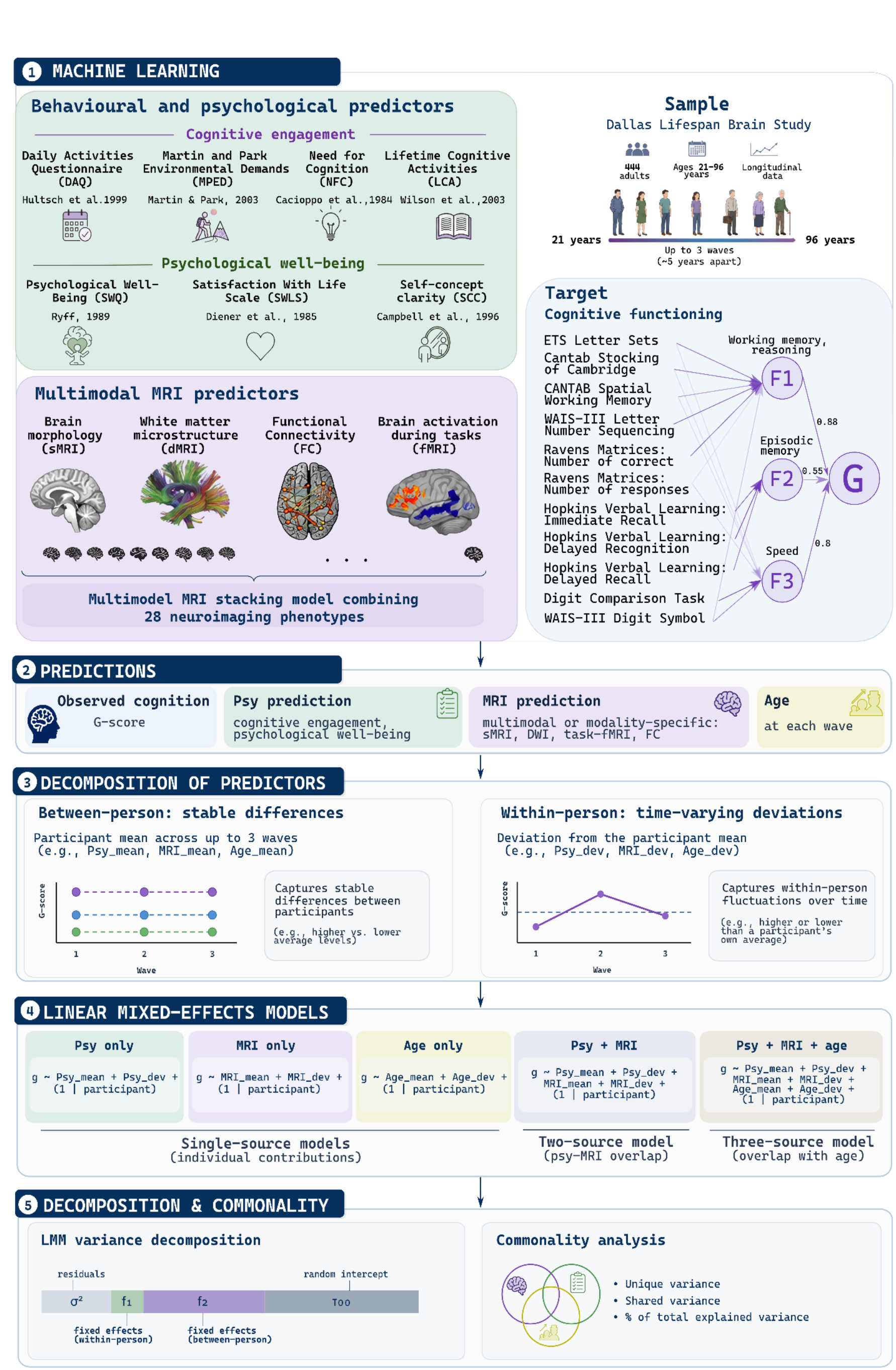
**Schematic representation of the study***. Note.* **1. Machine learning.** Measures of cognitive engagement and psychological well-being were derived from seven questionnaires. MRI predictors covered four modalities: structural MRI (sMRI), which measures brain morphology; diffusion-weighted imaging (DWI), which characterises white matter microstructure and connectivity; functional connectivity (FC), which captures correlations in BOLD signals across brain regions; and task-based functional MRI (task-fMRI), which measures task-related brain activation. The multimodal MRI stacking model combined predictions from 28 neuroimaging phenotypes. Cognitive functioning was estimated as a higher-order general cognitive factor (g-score) loading on three lower-order factors: working memory and reasoning, episodic memory, and processing speed, derived from 11 cognitive measurements. **2. Predictions.** Machine-learning models generated predictions of the g-score from cognitive engagement and well-being measures and MRI data. The MRI predictions included modality-specific and multimodal stacking models. These predictions, together with observed g-scores and age at each assessment wave, were used in the subsequent analyses. **3. Decomposition of predictors.** The resulting predictions and age were decomposed into between-person and within-person components. The between-person component was calculated as each participant’s mean across available waves, capturing differences in average levels between individuals. The within-person component was calculated as the deviation at each wave from the participant’s mean, capturing variation within individuals over time. **4. Linear mixed-effects models.** Five model specifications were applied to observed g-scores. All models included the between-person and within-person components of the corresponding predictors and a participant-specific random intercept. **5. Variance decomposition and commonality analysis.** Linear mixed-effects model variance decomposition was used to quantify the contributions of between-person and within-person predictors to variance in observed cognitive functioning. Commonality analysis partitioned explained variance into components unique to each predictor source and components shared among the combined prediction, MRI-derived prediction, and age. These contributions were examined for total variance, between-person differences, and within-person changes in cognitive functioning.

## Methods

### Participants

We analysed data from the Dallas Lifespan Brain Study (DLBS), a publicly available longitudinal multimodal neuroimaging dataset comprising three assessment waves approximately 4 to 5 years apart (Park et al., 2025; DOI: 10.18112/openneuro.ds004856.v1.0.2). Participants ranged from 21 to 96 years of age across the study period. Ethical approval was granted by the Institutional Review Board of the University of Texas Southwestern Medical Center (IRB nos. STU 072010-112, 072010-219, and 092015-003).

The DLBS includes repeated assessments of cognition, cognitive engagement, and psychological well-being, together with structural MRI, diffusion-weighted imaging, resting-state and task-based functional MRI. Detailed recruitment criteria, sample characteristics, and MRI acquisition procedures are reported in the DLBS documentation (Park et al., 2025). The broader cognitive sample comprised 450 participants (62.7% female; mean age at Wave 1 = 57.8 years, SD = 17.6) with data available for the 11 cognitive measurements used to estimate general cognitive functioning. Demographic characteristics are presented in Supplementary Table S1.

### Target: Cognitive score (g-score)

General cognitive functioning was represented by the same higher-order g-score developed and used in our preceding multimodal MRI study (Konopkina et al., 2026). Briefly, g was derived from 11 measurements from eight cognitive tasks: the Digit Comparison Task, WAIS-III Digit Symbol, WAIS-III Letter-Number Sequencing, CANTAB Spatial Working Memory, Hopkins Verbal Learning, Raven’s Matrices, ETS Letter Sets, and CANTAB Stockings of Cambridge.

The cognitive measurement model was estimated using exploratory structural equation modelling within confirmatory factor analysis (ESEM-within-CFA) in a five-fold cross-validation framework. Three first-order factors representing working memory/reasoning, episodic memory, and processing speed loaded onto a higher-order general cognitive factor. Factor scores were obtained separately within the training and test data for each fold. Full details of the measurement model, including factor selection, model fit, reliability, and fold-specific results, are reported in Konopkina et al. (2026). The original participant-level outer-fold assignments and corresponding g-scores were retained for the present analyses rather than re-estimated.

### Features: Cognitive engagement and psychological well-being measures

We constructed three feature sets using questionnaire summary scores rather than individual items: cognitive engagement, psychological well-being, and a combined set containing all measures. This allowed us to evaluate the predictive value of each domain separately and jointly.

Cognitive engagement: 12 features. We defined a cognitive engagement feature set comprising summary scores from four questionnaires indexing cognitively relevant engagement across everyday context, activity, and preference for effortful thought: Martin and Park Environmental Demands (MPED; Martin & Park, 2003), Daily Activities Questionnaire (DAQ; Hultsch et al., 1999), Lifetime Cognitive Activities (LCA; Wilson et al., 2003), and Need for Cognition (NFC; Cacioppo et al., 1984). The feature set included three MPED scores (perceived busyness, daily routines, and perceived forgetfulness), seven DAQ factor scores (physical activities, self-maintenance activities, social activities, integrative information activities, passive information processing, novel information processing, and travel activities), one LCA total score, and one NFC total score.

Psychological well-being: 8 features. We defined a second feature set comprising questionnaire-derived measures of psychological well-being and self-concept. This set included the total Self-Concept Clarity (SCC; Campbell et al., 1996) score, the total Satisfaction With Life Scale (SWLS; Diener et al., 1985) score, and six domain scores from Ryff Psychological Well-Being (Ryff, 1989). Scoring information and descriptive statistics for all 20 measures are provided in Supplementary Table S2.

Combined cognitive engagement and psychological well-being: 20 features. All 20 features were entered directly into each predictive algorithm rather than combined through stacking. All three predictor sets were evaluated using the same complete-case sample of 827 observations from 444 participants with data for all 20 features (Supplementary Table S3).

### Cognitive engagement and psychological well-being predictive modelling

We trained machine-learning models to predict the cognitive score (g-score) from the cognitive engagement, psychological well-being, and combined predictor sets using nested five-fold cross-validation. Across five outer iterations, one fold was held out for evaluation while the remaining four folds were used for model development. To prevent data leakage, all observations from the same participant were kept in the same outer fold, so that observations from the same participant could not occur in both training and validation folds.

Within each outer training set, hyperparameters were tuned using GridSearchCV with five-fold GroupKFold cross-validation grouped by participant in scikit-learn.

Hyperparameters were selected on the basis of validation performance using negative mean absolute error, and the final model was then retrained on the full outer training set using the selected values before evaluation on the held-out outer test set.

We evaluated five supervised learning algorithms: Partial Least Squares, Elastic Net, Random Forest, XGBoost and Kernel Ridge Regression. For Partial Least Squares, the number of latent components ranged from one to the number of predictors in the corresponding feature set. For Elastic Net models, we used the α values spanning from 10^-1 to 10^2 across 70 logarithmically spaced points, and the L1 ratios ranging from 0 to 1 across 25 equally spaced values. Random Forest regressors were assessed with 5,000 trees, maximum depths from 1 to 6, and two options for the number of features sampled at each split, namely the square root and log2 of the feature count. For XGBoost, we tuned the learning rate (η at 0.1, 0.2, or 0.3), tree depth (1 to 6), row subsampling (30%, 60%, or 100%), and both L1 (α) and L2 (λ) regularisation strengths over 0, 0.5, and 1. Finally, for Kernel Ridge Regression, we restricted the kernel to a linear form and searched a wide range of ridge penalties (α from 0 to 20). Hyperparameter search specifications and detailed cross-validation performance are provided in Supplementary Table S4.

Model performance was assessed using Pearson’s correlation coefficient (r), coefficient of determination (R²), mean absolute error (MAE), and mean squared error (MSE), calculated between predicted and observed g-scores. Fold-level performance metrics were averaged across the five outer test folds. For subsequent mixed-effects analyses, we retained the algorithm with the highest mean outer-fold Pearson correlation for each predictor set: Random Forest for the combined and cognitive engagement predictor sets, and Elastic Net for psychological well-being. The corresponding out-of-fold predictions were concatenated across the five outer test folds.

### Multimodal MRI prediction of cognitive functioning

The MRI prediction framework was based on our previous study using the same DLBS cohort (Konopkina et al., 2026). Arterial spin labelling (ASL) showed substantially lower predictive performance than the other modalities and was therefore excluded from the present analysis. We constructed a new multimodal prediction using the remaining 28 feature sets across four modalities. Diffusion-weighted imaging (DWI) contributed 16 feature sets representing whole-brain structural connectivity and tractometry. Structural MRI (sMRI) contributed five feature sets describing cortical thickness, cortical surface area, cortical grey-matter volume, subcortical volume, and global brain morphology. Task-fMRI contributed four regional activation contrasts derived from the Scenes and Words tasks. Functional connectivity (FC) contributed three feature sets: resting-state connectivity and task-based connectivity during the Scenes and Words tasks. The full list of 28 neuroimaging feature sets and the predictive performance of the revised stacking configurations are provided in Supplementary Table S5.

The neuroimaging features were derived using the preprocessing procedures described in Konopkina and colleagues (2026). Briefly, diffusion data were processed using QSIPrep and pyAFQ to derive structural-connectivity and tract-level measures. Structural MRI measures were obtained from FreeSurfer outputs generated within the fMRIPrep workflow. BOLD data were preprocessed with fMRIPrep before extraction of task-evoked activation and functional-connectivity features. Modality-appropriate cortical and subcortical parcellations were used rather than imposing a single atlas across all MRI measures. Detailed acquisition parameters, preprocessing procedures, and quality-control specifications are provided in Park et al. (2025) and Konopkina et al. (2026).

We retained the phenotype-specific predictions generated in our previous study. Each of the 28 neuroimaging feature sets had been used separately to predict the same fold-specific g-score using nested five-fold cross-validation. All observations from a participant were assigned to the same outer fold, ensuring that participants in the held-out test set did not contribute to model training. As in the cognitive engagement and psychological well-being analyses, five first-level algorithms had been evaluated for each feature set: Partial Least Squares, Elastic Net, Random Forest, XGBoost and Kernel Ridge Regression. Hyperparameters were tuned within the outer training data using five inner folds, with negative mean absolute error as the optimisation criterion.

Given the improved predictive accuracy achieved by stacking in our previous study, we adopted the same approach here. Predictions from individual phenotype-specific models served as input features for a second-level model, allowing information across MRI modalities to be integrated into a single cognitive prediction. We fitted the multimodal stacking model using predictions from the 28 retained neuroimaging feature sets. We evaluated the five previously trained first-level algorithms in combination with Random Forest as the second-level learner. Kernel Ridge Regression at the first level, followed by Random Forest at the second level, achieved the highest mean predictive performance across the five outer test folds and was selected for subsequent analyses. Within each outer fold, the corresponding phenotype-specific predictions served as second-level features. The stacking model was fitted and tuned using the outer training data and then applied to the held-out phenotype-level predictions. Thus, each participant’s multimodal MRI-derived g-score was obtained from a model fitted without that participant’s observations. We also retained the out-of-sample predictions from the four modality-specific stacking models developed in Konopkina et al. (2026), without refitting them. All MRI-derived predictions were matched by participant and assessment wave to observed g-scores and the corresponding cognitive engagement and psychological well-being predictions.

### Linear mixed-effects models and variance decomposition

To complement conventional machine-learning performance metrics, we used linear mixed-effects models (LMMs) to evaluate the associations between out-of-sample predictions and observed cognitive functioning while accounting for repeated observations within participants. The ESEM-derived observed g-score served as the outcome. Models included a participant-specific random intercept and were fitted using maximum likelihood in R with lme4 and lmerTest (Bates et al., 2015; Kuznetsova et al., 2017).

We first examined predictions based on cognitive engagement, psychological well-being, and both domains combined. Analyses included 653 observations from 270 participants with at least two available assessment waves. Observed and predicted g-scores were z-standardised within this sample. Each prediction was decomposed into a between-person component, defined as the participant’s mean predicted g-score across available waves, and a within-person component, defined as the wave-specific deviation from that mean. Both components were included as fixed effects in separate models for each prediction, using the following model specification:

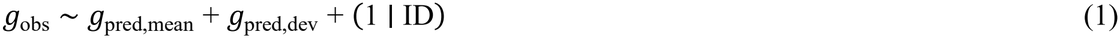

The mean term assessed whether participants with higher average predicted g-scores also had higher observed cognitive functioning, whereas the deviation term assessed whether wave-specific departures from a participant’s average predicted g-score were associated with corresponding variation in observed cognition.

The same model structure was applied separately to the multimodal and modality-specific MRI predictions. For each MRI prediction, analyses were restricted to participants with corresponding cognitive engagement and well-being predictions available across at least two waves. MRI predictions were z-standardised within their respective matched samples, whereas observed g-scores and predictions from cognitive engagement and well-being measures retained their standardisation from the full longitudinal sample of 270 participants.

To quantify the variance accounted for by these predictions, we calculated three LMM-based R² measures following Rights and Sterba (2019), using the r2mlm package (Shaw et al., 2022). We distinguished variance associated with the within-person fixed effect (*V_f_*_1_), the between-person fixed effect (*V_f_*_2_), the random intercept (*V_m_*), and the residual (*V_resid_*). Random-slope variance (*V_v_*) was zero because the models did not include random slopes.

Marginal R² represents the proportion of total model-implied variance accounted for by both fixed effects:

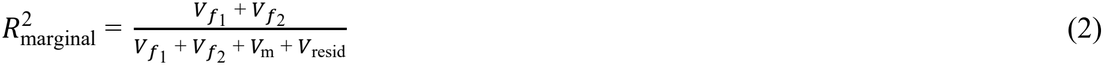

Within-person R² represents the proportion of within-person variance accounted for by the wave-specific deviations in predicted cognitive functioning:

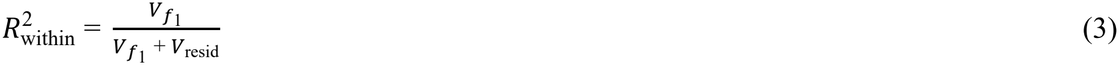

Between-person R² represents the proportion of between-person variance accounted for by differences in participants’ mean predicted cognitive functioning:

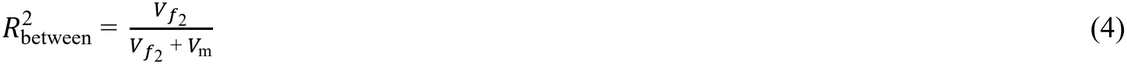

Because these measures are calculated relative to different sources of variance, between-person and within-person R² cannot be summed to obtain marginal R². We also report conditional R² and the adjusted intraclass correlation coefficient (ICC), obtained using the sjPlot package. Conditional R² represents the proportion of total model-implied variance accounted for by both fixed and random effects:

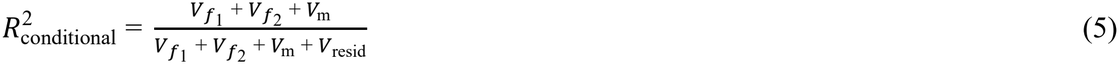

The adjusted intraclass correlation coefficient (ICC) quantified the proportion of variance remaining after accounting for fixed effects that was attributable to between-person differences:

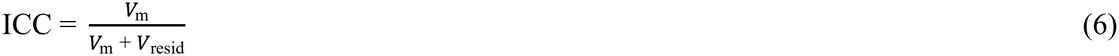

### Feature importance of cognitive engagement and psychological well-being

To characterise associations between individual cognitive engagement and psychological well-being features and model-predicted cognitive functioning, we used linear mixed-effects models (LMMs). Out-of-sample predictions from models trained on the combined cognitive engagement and psychological well-being predictor set were pooled across the five outer test folds and matched to the corresponding observed g-scores and all 20 features.

We first fitted a separate random-intercept LMM for each feature, using predicted cognitive functioning as the outcome:

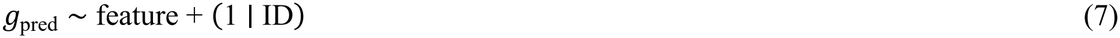

To compare associations with predicted and observed cognitive functioning, we also fitted separate random-intercept LMMs for each feature, using observed cognitive functioning as the outcome:

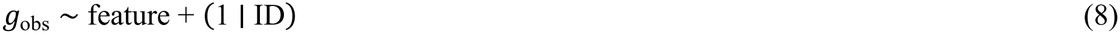

To distinguish between-person and within-person associations with predicted cognitive functioning, we decomposed each feature into its participant-specific mean across available waves (feature_mean) and its wave-specific deviation from that mean (feature_dev). For participants with at least two assessments, we fitted a separate LMM for each feature, including both components simultaneously:

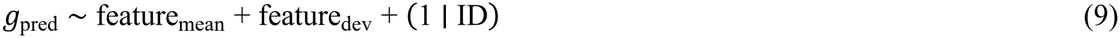

Predicted cognition, observed cognition, and all features were z-standardised before analysis. For the decomposed models, variables were standardised within the longitudinal subsample before calculating participant means and deviations.

All models were fitted using maximum likelihood in R with lme4 and lmerTest. We extracted fixed-effect estimates and profile-likelihood 95% confidence intervals. To account for multiple testing, p-values were adjusted using the Benjamini–Hochberg false discovery rate (FDR) correction across the 20 features, separately for each of the four analyses: observed cognition, predicted cognition, between-person associations, and within-person associations. Associations with FDR-adjusted p <.05 were considered statistically significant.

### Commonality between combined cognitive engagement and well-being, and multimodal MRI predictions

Next, we tested whether the cognition-relevant variance associated with the combined cognitive engagement and well-being prediction was distinct from, or already captured by, the multimodal MRI prediction. These analyses were restricted to participants with both predictions available across at least two waves, giving 590 observations from 247 participants.

After restricting the sample, we recalculated participant means and wave-specific deviations for both predictions and age using only the matched observations. We then fitted a joint mixed-effects model including the between-person and within-person components of both predictions:

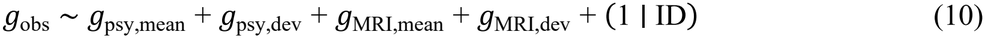

In this and subsequent equations, the subscript ‘psy’ denotes the prediction based on the combined set of cognitive engagement and psychological well-being measures.

We used commonality analysis (Lai et al., 2022; Nimon et al., 2008) to partition the model’s marginal R² into variance uniquely associated with individual predictors and variance shared among them. Commonality analysis compares marginal R² across models containing different combinations of fixed-effect predictors. Using the glmm.hp package, we calculated unique and shared variance components across four predictors: the between-person and within-person components of the combined cognitive engagement and psychological well-being prediction and the corresponding components of the MRI prediction. We then aggregated these commonality components by predictor source to quantify the variance unique to each prediction and shared between them, irrespective of whether it reflected between-person or within-person variation. At the predictor-source level, the resulting commonality components can be expressed as:

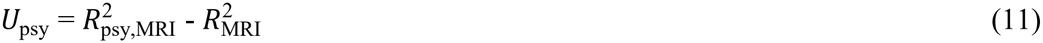

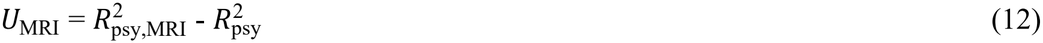

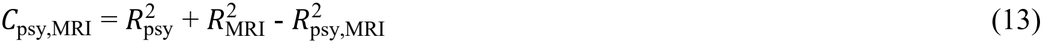

where R² denotes marginal R² from the corresponding mixed-effects model, with each predictor source represented by its participant-mean and wave-specific deviation terms. The proportion of cognitive variance captured by cognitive engagement and well-being prediction that was also captured by MRI was calculated as:

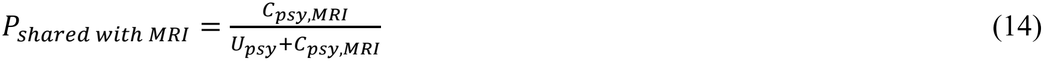

To examine whether the overlap primarily reflected differences between participants or variation within participants, we separately summed commonality fractions containing the participant-mean terms of both predictions and those containing both wave-specific deviation terms. These summaries were expressed relative to total model-implied variance, rather than the level-specific variance used for the R² measures reported above. We repeated the analysis for each MRI modality using its corresponding matched sample.

We also calculated the relative overlap with MRI prediction at the between-person and within-person levels:

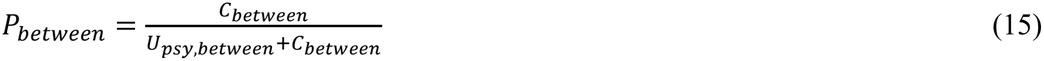

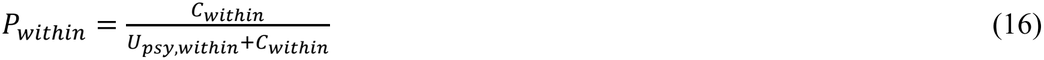

where C denotes the sum of commonality fractions containing both corresponding predictor terms, and U denotes the sum of fractions containing the corresponding term for cognitive engagement and well-being prediction but not the MRI prediction. The between-person and within-person components were not necessarily mutually exclusive, as commonality fractions containing all four predictor terms could contribute to both. All overlap ratios were calculated from the original commonality fractions.

### Age-related overlap between combined cognitive engagement and well-being prediction and multimodal MRI prediction

Finally, we examined how much of the cognitive variance shared between the two predictions was also shared with age. Age at cognitive assessment was centred by subtracting the minimum observed age and decomposed into between-person and within-person components using the same matched observations. The between-person component represented each participant’s mean centred age across available waves, whereas the within-person component represented the deviation at each wave from that mean. For comparison, we fitted an age-only mixed-effects model using the same matched sample:

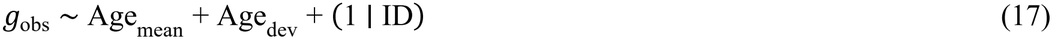

We extended the joint mixed-effects model to include both age components:

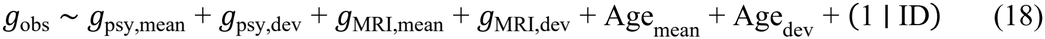

Commonality analysis partitioned the model’s marginal R² into components unique to each of the three predictor sources, shared between pairs of sources, or shared among all three. We also summarised between-person and within-person contributions using the corresponding participant-mean and deviation terms, as described above. For the relative overlap visualisation (Figure 5B), the commonality components associated with the cognitive engagement and well-being prediction were expressed as percentages of their sum, separately for the total, between-person, and within-person components in each model. The sum itself was also reported as a percentage of total cognitive variance.

The proportion of cognitive variance shared between the two predictions that was also shared with age was calculated as:

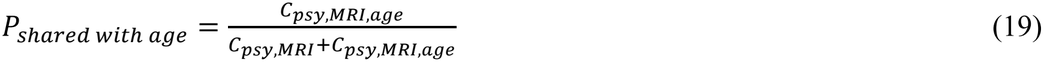

where *C_psy_*_,*MRI*,*age*_ denotes variance shared among all three predictor sources, and *C_psy_*_,*MRI*_ denotes variance shared exclusively between the cognitive engagement and well-being prediction and the MRI prediction in the age-inclusive model.

## Results

### Prediction of cognitive functioning from cognitive engagement and psychological well-being

We evaluated five machine-learning algorithms for predicting general cognitive functioning from cognitive engagement, psychological well-being, and the two domains combined. Mean performance across the five outer test folds was highest for the combined predictor set (r =.48–.50, R² =.21–.22), followed by cognitive engagement (r =.45–.48, R² =.18–.21) and psychological well-being (r =.28–.32, R² =.04–.08; Table 1).

**Table 1.** Cross-validated performance of cognitive functioning prediction models using cognitive engagement and psychological well-being.

| **Predictor set** | **Algorithm** | **MSE** | **MAE** | **R<sup>2</sup>** | **Pearson r** |
|---|---|---|---|---|---|
| Cognitive engagement | Elastic Net | 0.61 | 0.62 | 0.21 | 0.48 |
|  | Kernel Ridge Regression | 0.61 | 0.62 | 0.21 | 0.48 |
|  | Partial Least Squares | 0.62 | 0.62 | 0.20 | 0.48 |
|  | Random Forest | 0.62 | 0.64 | 0.20 | 0.48 |
|  | XGBoost | 0.63 | 0.64 | 0.18 | 0.45 |
| Psychological well-being | Elastic Net | 0.71 | 0.68 | 0.08 | 0.32 |
|  | Kernel Ridge Regression | 0.71 | 0.68 | 0.08 | 0.32 |
|  | Partial Least Squares | 0.71 | 0.68 | 0.08 | 0.32 |
|  | Random Forest | 0.72 | 0.69 | 0.07 | 0.30 |
|  | XGBoost | 0.75 | 0.70 | 0.04 | 0.28 |
| Combined model | Elastic Net | 0.61 | 0.62 | 0.22 | 0.49 |
|  | Kernel Ridge Regression | 0.61 | 0.62 | 0.22 | 0.49 |
|  | Partial Least Squares | 0.61 | 0.62 | 0.22 | 0.49 |
|  | Random Forest | 0.61 | 0.63 | 0.21 | 0.50 |
|  | XGBoost | 0.61 | 0.63 | 0.21 | 0.48 |

*Note.* Values represent mean out-of-sample performance across five participant-grouped cross-validation folds. The combined predictor set includes both cognitive engagement and psychological well-being measures. MSE = mean squared error; MAE = mean absolute error; R<sup>2</sup> = predictive coefficient of determination; Pearson r = correlation between predicted and observed cognitive functioning. Higher R<sup>2</sup> and r, and lower MSE and MAE, indicate better predictive performance.

Differences in predictive performance across the five algorithms were small within each predictor set. Based on mean outer-fold r, Random Forest performed best for the combined predictor set (r =.50, R² =.21) and cognitive engagement (r =.48, R² =.20), whereas Elastic Net performed best for psychological well-being (r =.32, R² =.08). Combining both domains yielded the strongest prediction, followed closely by cognitive engagement alone, whereas psychological well-being showed weaker predictive performance (Figure 2).

**Figure 2.**
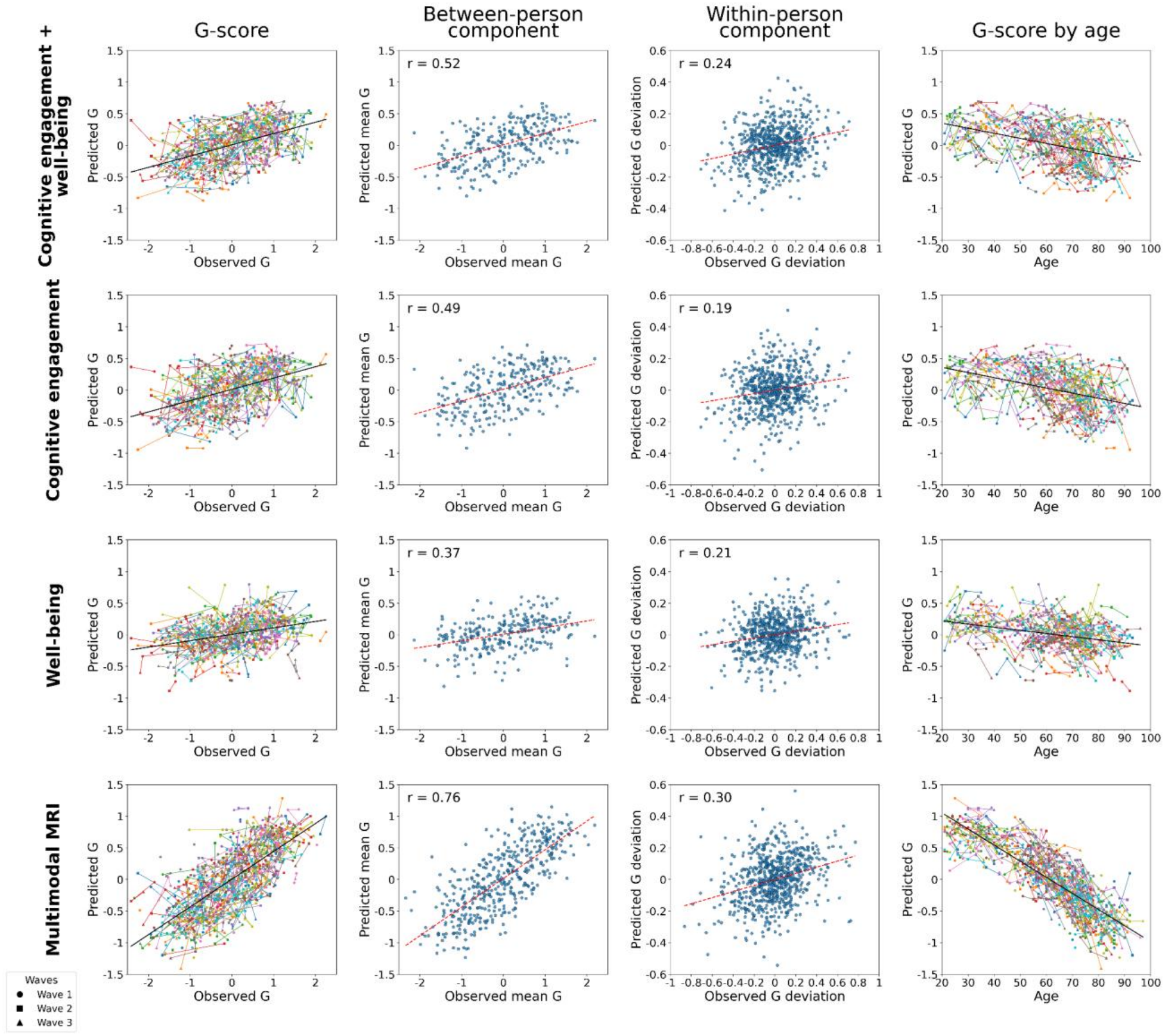
*Observed and predicted general cognitive functioning: between-person, within-person, and age-related patterns. Note.* The figure compares four models predicting cognitive functioning (g-score): combined cognitive engagement and psychological well-being, cognitive engagement alone, psychological well-being alone, and multimodal MRI (rows, top to bottom). The first column displays the correspondence between observed and predicted g-scores across assessment waves. The second and third columns separate between-person and within-person variation. Between-person associations are calculated using participant-specific averages of observed and predicted g-scores across available waves, whereas within-person associations are calculated using deviations from these averages at each wave. Red dashed lines represent linear fits, with Pearson correlation coefficients (r) reported in each panel. The final column shows predicted g-scores as a function of chronological age. In the first and fourth columns, coloured lines connect repeated observations from individual participants, and marker shapes distinguish assessment waves (circles: Wave 1; squares: Wave 2; triangles: Wave 3). Black solid lines indicate overall linear trends.

In addition to conventional machine-learning performance metrics, we evaluated the predictions using decomposed linear mixed-effects models to account for repeated observations within participants. Marginal R² was highest for the combined model (.253), followed by cognitive engagement (.228) and psychological well-being (.125).

### Between-person and within-person decomposition of cognitive engagement and well-being predictions

To determine whether the associations with cognitive functioning reflected differences between participants, changes within participants over time, or both, we decomposed each predicted g-score into between-person and within-person components. The between-person component represented each participant’s average predicted g-score across waves, whereas the within-person component represented the deviation at each wave from that participant’s own mean. Both components were entered simultaneously into random-intercept mixed-effects models predicting observed g-score.

All three prediction sets were associated with observed cognitive functioning at both the between-person and within-person levels, although the between-person associations were considerably larger (Table 2; Supplementary Table S6). For the combined cognitive engagement and well-being prediction, participants with higher average predicted g-scores also had higher observed cognitive functioning, β = 0.55, SE = 0.05, p <.001. Within participants, wave-specific increases in predicted g-score relative to their own average were also significantly associated with higher observed cognition, but more weakly, β = 0.16, SE = 0.03, p <.001. Variance decomposition showed that the combined prediction accounted for 27.8% of between-person variance and 3.6% of within-person variance in observed cognitive functioning (Figure 3; Supplementary Table S7).

**Figure 3.**
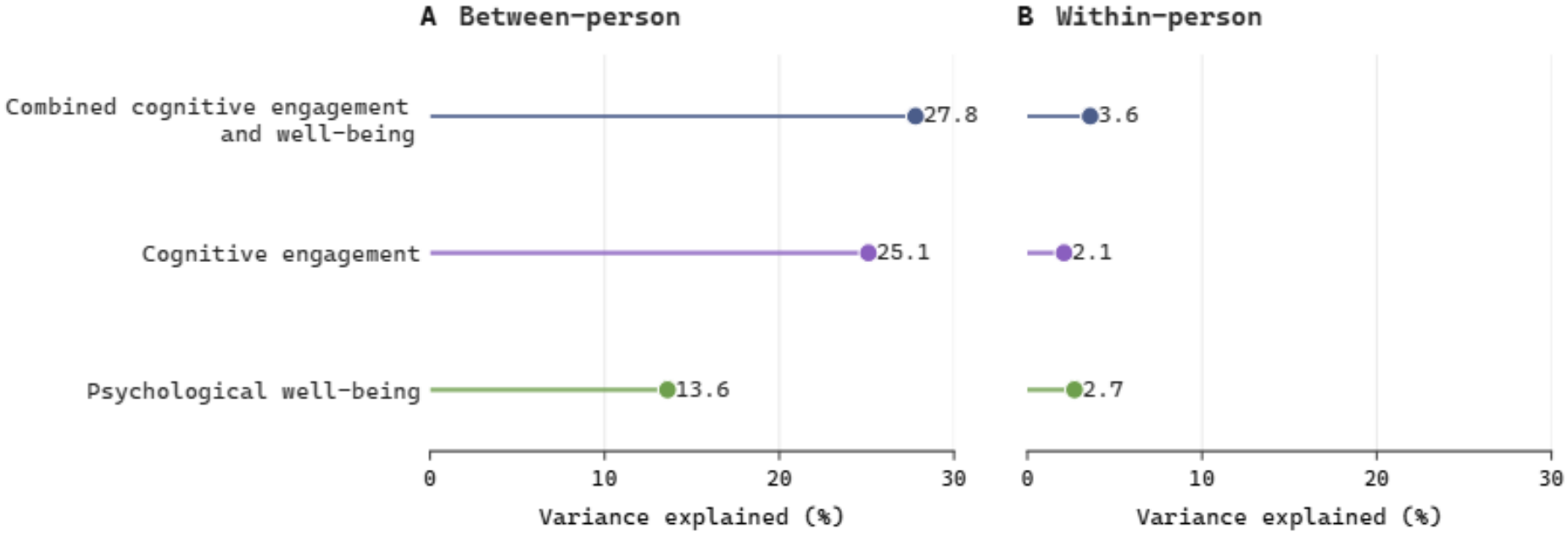
*Between-person and within-person cognitive variance accounted for by cognitive engagement and well-being predictions. Note.* Panel A shows the proportion of between-person variance accounted for by predictions based on combined cognitive engagement and psychological well-being, cognitive engagement alone, and psychological well-being alone. Panel B shows the corresponding proportions of within-person variance. Percentages represent level-specific R² estimates from decomposed linear mixed-effects models using the corresponding out-of-sample predictions. Between-person and within-person R² are calculated relative to variance at their respective levels and therefore do not sum to the marginal R².

**Table 2.** Mixed-effects model estimates for predictions of cognitive functioning from cognitive engagement and well-being.

| **Predictor or statistic** | **Combined engagement and well-being** |  |  |  | **Cognitive engagement** |  |  |  | **Psychological well-being** |  |  |  |
|  | **Estimate** | **SE** | **p** | **df** | **Estimate** | **SE** | **p** | **df** | **Estimate** | **SE** | **p** | **df** |
|---|---|---|---|---|---|---|---|---|---|---|---|---|
| Intercept | -0.02 | 0.05 | .667 | 648 | -0.02 | 0.05 | .644 | 648 | -0.03 | 0.06 | .607 | 648 |
| Predicted g-score: participant mean | 0.55 | 0.05 | < .001 | 648 | 0.52 | 0.06 | < .001 | 648 | 0.39 | 0.06 | < .001 | 648 |
| Predicted g-score: wave-specific deviation | 0.16 | 0.03 | < .001 | 648 | 0.12 | 0.03 | < .001 | 648 | 0.13 | 0.03 | < .001 | 648 |
| **Random effects and model fit** |  |  |  |  |  |  |  |  |  |  |  |  |
| Residual variance (σ<sup>2</sup>) | 0.10 |  |  |  | 0.10 |  |  |  | 0.10 |  |  |  |
| Random-intercept variance (τ<sub>00</sub>) | 0.66 |  |  |  | 0.68 |  |  |  | 0.79 |  |  |  |
| ICC | .87 |  |  |  | .87 |  |  |  | .89 |  |  |  |
| Participants | 270 |  |  |  | 270 |  |  |  | 270 |  |  |  |
| Observations | 653 |  |  |  | 653 |  |  |  | 653 |  |  |  |
| Marginal R<sup>2</sup> / conditional R<sup>2</sup> | .253 / .901 |  |  |  | .228 / .899 |  |  |  | .125 / .900 |  |  |  |
| Deviance | 1109.713 |  |  |  | 1128.319 |  |  |  | 1161.278 |  |  |  |
| AIC | 1132.824 |  |  |  | 1151.334 |  |  |  | 1184.149 |  |  |  |

*Note.* Estimates are fixed-effect coefficients. Participant-mean and wave-specific deviation terms were entered simultaneously in each model. SE = standard error; ICC = intraclass correlation coefficient; AIC = Akaike information criterion. Each model included a participant-specific random intercept; residual and random-intercept values are variances.

A similar pattern was observed for cognitive engagement alone. The between-person association was β = 0.52, SE = 0.06, p <.001, compared with β = 0.12, SE = 0.03, p <.001 at the within-person level. Cognitive engagement accounted for 25.1% of between-person variance and 2.1% of within-person variance. Psychological well-being showed a smaller between-person association, β = 0.39, SE = 0.06, p <.001, but a comparable within-person association, β = 0.13, SE = 0.03, p <.001. It accounted for 13.6% of between-person variance and 2.7% of within-person variance. Adjusted ICCs ranged from .87 to .89, indicating that most of the cognitive variance in each model occurred between participants.

Overall, all three predictions captured substantially more between-person than within-person cognitive variance. The combined prediction accounted for the largest proportion of between-person variance, closely followed by cognitive engagement alone, whereas the differences among the three predictions were much smaller at the within-person level.

### Cognitive engagement and psychological well-being measures associated with predicted cognitive functioning

Associations with model-predicted cognitive functioning varied considerably across the 20 measures (Figure 4; Supplementary Table S8). Perceived busyness showed the largest positive coefficient (β =.65, 95% CI [.60,.70]), followed by need for cognition (β =.50, 95% CI [.44,.56]), novel information processing (β =.41, 95% CI [.35,.46]), and personal growth (β =.36, 95% CI [.30,.42]). Several other measures showed smaller positive associations, whereas daily routines had the largest negative coefficient (β = −.22, 95% CI [−.28, −.15]). These associations remained significant after FDR correction.

**Figure 4.**
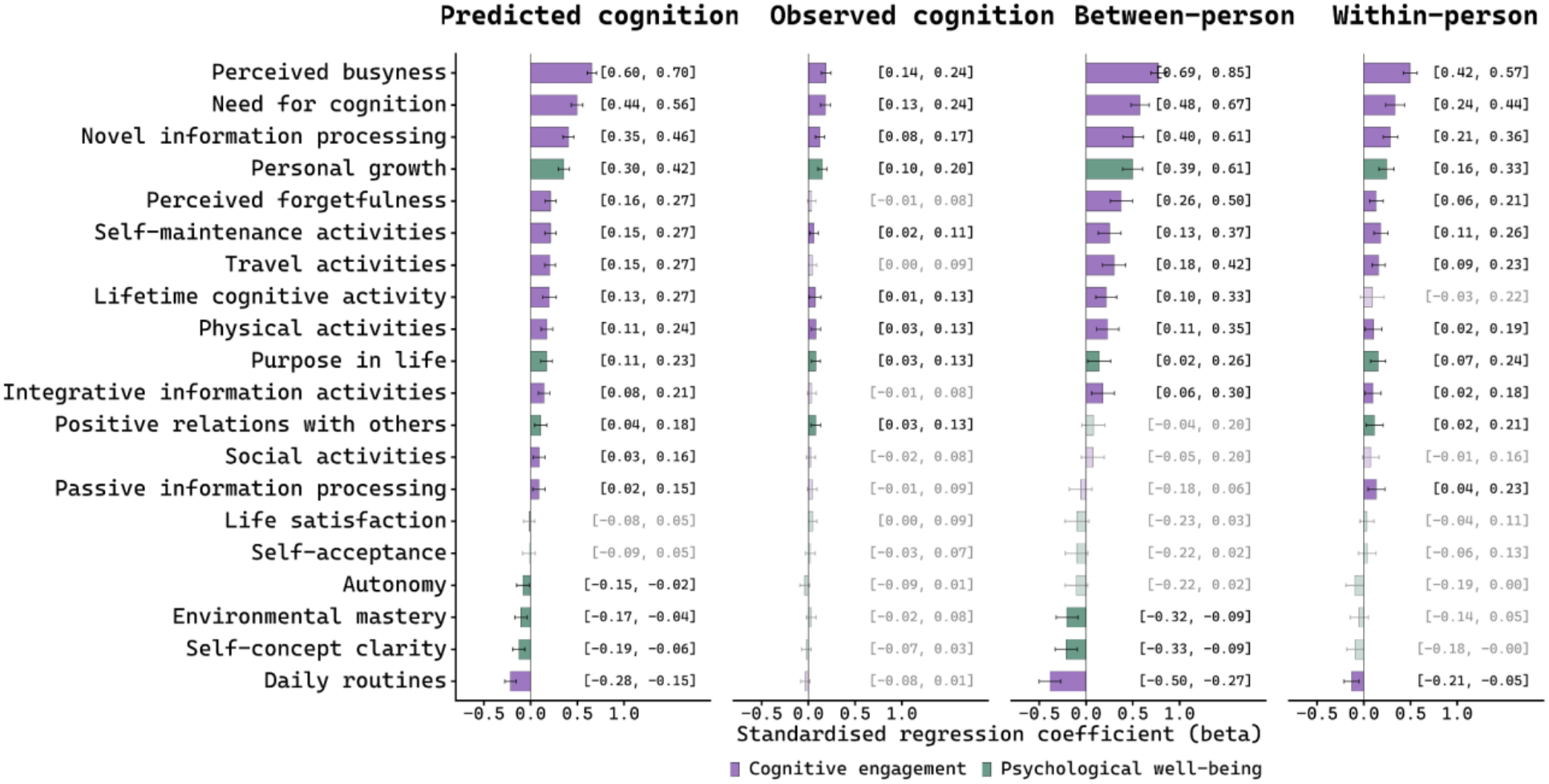
Associations of individual cognitive engagement and psychological well-being measures with predicted and observed cognitive functioning. Note. Bars represent standardised fixed-effect coefficients from separate random-intercept linear mixed-effects models. The between-person and within-person panels show coefficients from models including participant-specific feature means and deviations simultaneously. Error bars represent profile-likelihood 95% confidence intervals. Lighter bars indicate associations that did not remain statistically significant after Benjamini–Hochberg FDR correction (adjusted p ≥.05).

**Figure 5.**
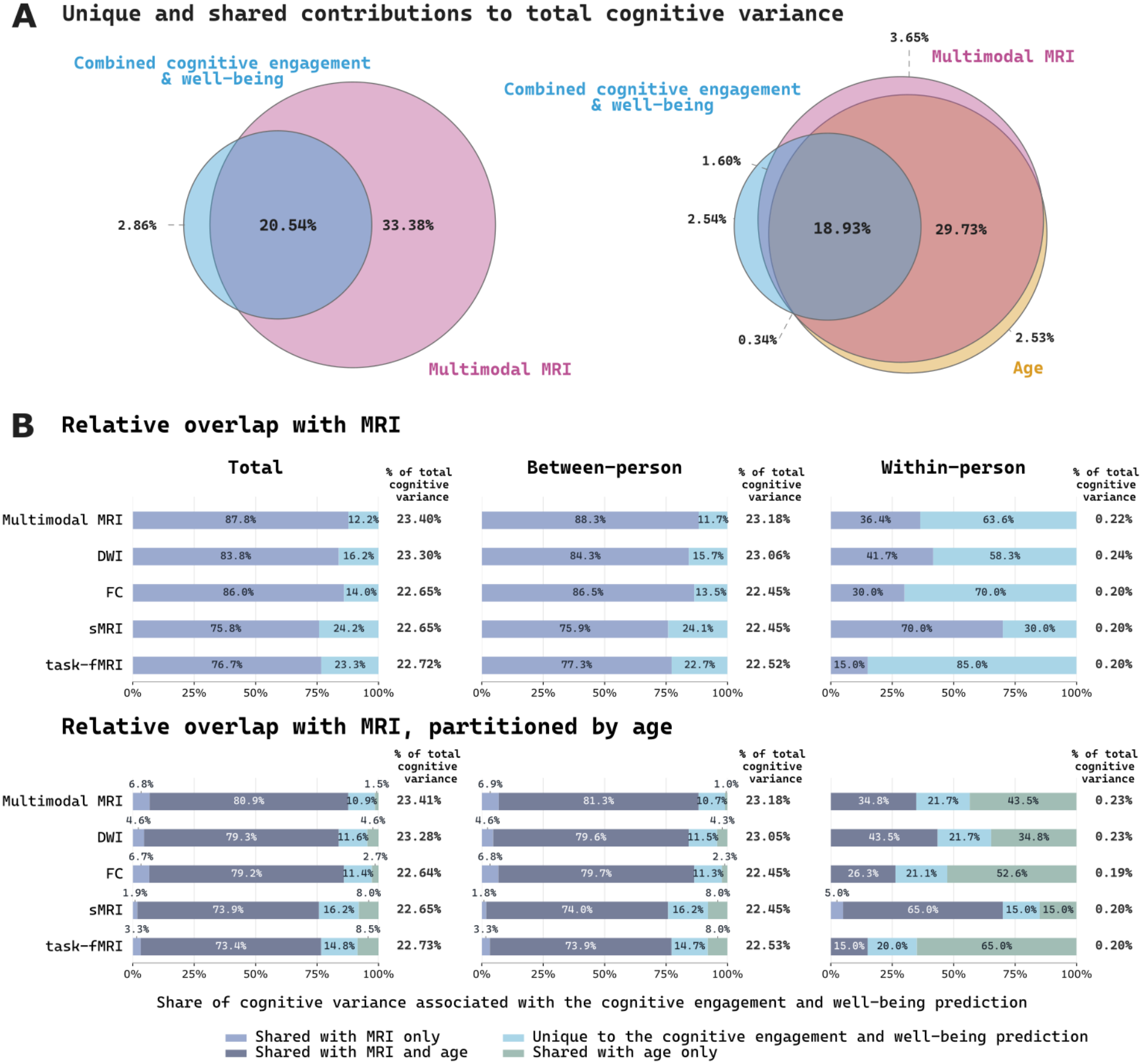
Unique and shared contributions of cognitive engagement and well-being, MRI, and age to variance in cognitive functioning. Note. **(A)** Euler diagrams showing the unique and shared contributions of the combined cognitive engagement and psychological well-being prediction and multimodal MRI prediction, without (left) and with (right) age. Values are expressed as percentages of total cognitive variance. Diagram areas approximate the corresponding variance components. **(B)** Relative overlap with multimodal and modality-specific MRI predictions, presented separately for total, between-person, and within-person components, without (upper row) and with (lower row) age. Each stacked bar represents 100% of the cognitive variance associated with the cognitive engagement and well-being prediction for the corresponding model and component. Coloured segments indicate the proportions unique to this prediction or shared with MRI, age, or both. Values to the right of each bar indicate the percentage of total cognitive variance represented by the entire bar. Between-person and within-person components were obtained by aggregating commonality fractions containing the corresponding participant-mean and wave-specific deviation terms, respectively, and are not necessarily mutually exclusive.

Decomposing these measures into between-person and within-person components showed that the strongest associations with predicted cognition were present at both levels, but were generally larger between participants. Perceived busyness showed the largest coefficients at both the between-person (β =.77, 95% CI [.69,.85]) and within-person levels (β =.50, 95% CI [.42,.57]). A similar pattern was observed for need for cognition (between-person: β =.58, 95% CI [.48,.67]; within-person: β =.34, 95% CI [.24,.44]), novel information processing (β =.50, 95% CI [.40,.61]; β =.29, 95% CI [.21,.36]), and personal growth (β =.50, 95% CI [.39,.61]; β =.24, 95% CI [.16,.33]). Daily routines showed negative associations at both levels (β = −.39, 95% CI [−.50, −.27]; β = −.13, 95% CI [−.21, −.05]).

For comparison, associations with observed cognitive functioning were substantially smaller. Perceived busyness (β =.19, 95% CI [.14,.24]) and need for cognition (β =.18, 95% CI [.13,.24]) showed the largest positive coefficients, followed by personal growth (β =.15, 95% CI [.10,.20]) and novel information processing (β =.12, 95% CI [.08,.17]). Although these measures were also among the strongest correlates of predicted cognition, some other associations differed between predicted and observed cognition. For example, daily routines and perceived forgetfulness showed associations with predicted cognition, whereas their coefficients for observed cognition were close to zero (β = −.03, 95% CI [−.08,.01], and β =.04, 95% CI [−.01,.08], respectively).

### Multimodal MRI prediction of cognitive functioning

The multimodal MRI prediction combined information from 28 neuroimaging feature sets spanning structural MRI (sMRI), diffusion-weighted imaging (DWI), task-fMRI, and resting-state and task-based functional connectivity (FC), building on the framework developed in our previous study (Konopkina et al., 2026). The best-performing stacking configuration used Kernel Ridge Regression at the first level and Random Forest at the second level, achieving a mean out-of-sample correlation of r =.73 and R² =.51 across five outer test folds. In a decomposed linear mixed-effects model, the multimodal MRI prediction accounted for 59.8% of between-person variance and 3.7% of within-person variance in observed cognitive functioning, with a marginal R² of .539 (Table 3).

**Table 3.** Predictive performance of multimodal and modality-specific MRI models.

| **MRI prediction** | **Pearson r** | **Predictive R<sup>2</sup>** | **Marginal R<sup>2</sup> (LMM)** | **Between-person R<sup>2</sup>** | **Within-person R<sup>2</sup>** |
|---|---|---|---|---|---|
| Multimodal MRI | .73 | .51 | .539 | 59.8% | 3.7% |
| DWI | .69 | .47 | .517 | 57.0% | 5.8% |
| Task-fMRI | .66 | .43 | .515 | 57.4% | 1.4% |
| FC | .69 | .46 | .504 | 56.0% | 2.1% |
| sMRI | .66 | .43 | .435 | 47.6% | 6.7% |

*Note.* Pearson's r and predictive R<sup>2</sup> represent out-of-sample predictive performance, averaged across five outer cross-validation folds. To account for repeated observations within participants, we also evaluated the predictions using linear mixed-effects models with participant-specific random intercepts. Marginal R<sup>2</sup> represents the proportion of total variance accounted for by the fixed effects, while between-person and within-person R<sup>2</sup> represent the proportions of variance accounted for by differences between participants and variation within participants over time, respectively.

We also examined the associations between modality-specific MRI predictions and observed cognitive functioning. Across individual MRI modalities, mean out-of-sample correlations ranged from r =.66 to .69, and predictive R² ranged from .43 to .47 (Table 3). Marginal R² was highest for DWI (.517), followed by task-fMRI (.515), FC (.504), and sMRI (.435), all below the multimodal prediction (.539). Between-person R² ranged from 47.6% for sMRI to 57.4% for task-fMRI, with multimodal MRI accounting for the largest proportion (59.8%). At the within-person level, sMRI (6.7%) and DWI (5.8%) outperformed multimodal MRI (3.7%), whereas FC (2.1%) and task-fMRI (1.4%) showed lower R² values (Supplementary Table S7). Within-person associations were statistically significant for all five MRI predictions (p <.001 for all except task-fMRI, p =.004; Supplementary Table S6). Thus, all MRI predictions accounted for substantially more variation in cognitive functioning between participants than within participants over time.

The multimodal and modality-specific MRI predictions were subsequently used to examine their overlap with the prediction based on cognitive engagement and psychological well-being.

### Overlap between cognitive engagement and well-being prediction and multimodal MRI

To determine whether the cognition-related variance captured by the combined cognitive engagement and well-being prediction was distinct from or shared with multimodal MRI prediction, we fitted a joint random-intercept mixed-effects model containing the between-person and within-person components of both predictions. This analysis included 590 observations from 247 participants with both predictions available across at least two waves.

In the joint model, the multimodal MRI prediction showed larger associations with observed cognitive functioning at both levels. Between participants, the MRI prediction was associated with observed g-score at β = 0.67, SE = 0.05, p <.001, compared with β = 0.20, SE = 0.05, p <.001 for the combined prediction. Within participants, the corresponding associations were β = 0.21, SE = 0.05, p <.001 for MRI and β = 0.11, SE = 0.04, p =.003 for the combined prediction. Marginal R² increased from .539 in the MRI-only model to .568 in the joint model (Table 4).

**Table 4.** Mixed-effects model estimates for associations between observed cognition and predictions from cognitive engagement, well-being, and multimodal MRI.

| **Predictor or statistic** | **MRI only** |  |  |  | **MRI + cognitive engagement & well-being prediction** |  |  |  |
|  | **Estimate** | ***SE*** | ***p*** | ***df*** | **Estimate** | ***SE*** | ***p*** | ***df*** |
|---|---|---|---|---|---|---|---|---|
| Intercept | 0.02 | 0.04 | .581 | 585 | 0.02 | 0.04 | .667 | 583 |
| MRI prediction: participant mean | 0.76 | 0.04 | < .001 | 585 | 0.67 | 0.05 | < .001 | 583 |
| MRI prediction: wave-specific deviation | 0.23 | 0.05 | < .001 | 585 | 0.21 | 0.05 | < .001 | 583 |
| Combined cognitive engagement & well-being prediction: participant mean | - | - | - | - | 0.20 | 0.05 | < .001 | 583 |
| Combined cognitive engagement & well-being prediction: wave-specific deviation | - | - | - | - | 0.11 | 0.04 | .003 | 583 |
| **Random effects and model fit** |  |  |  |  |  |  |  |  |
| Residual variance (σ<sup>2</sup>) | 0.10 |  |  |  | 0.10 |  |  |  |
| Random-intercept variance (τ<sub>00</sub>) | 0.36 |  |  |  | 0.34 |  |  |  |
| ICC | .78 |  |  |  | .77 |  |  |  |
| Participants | 247 |  |  |  | 247 |  |  |  |
| Observations | 590 |  |  |  | 590 |  |  |  |
| Marginal R<sup>2</sup> / conditional R<sup>2</sup> | .539 / .899 |  |  |  | .568 / .902 |  |  |  |
| Deviance | 876.403 |  |  |  | 850.973 |  |  |  |
| AIC | 899.672 |  |  |  | 887.474 |  |  |  |

*Note.* Both models used 590 observations from 247 participants and included participant-specific random intercepts. MRI and combined cognitive engagement & well-being predictions were decomposed into participant means (between-person components) and wave-specific deviations (within-person components). *Estimate* = fixed-effect coefficient; *SE* = standard error; *df* = degrees of freedom; ICC = intraclass correlation coefficient; AIC = Akaike information criterion. A dash indicates a predictor not included in the MRI-only model. The R<sup>2</sup> statistics summarise mixed-effects model fit, not the unique or shared variance components from commonality analysis.

Commonality analysis showed substantial overlap between the two predictions (Figure 5A). Of the total variance in observed cognitive functioning, 33.38% was unique to the multimodal MRI prediction, 2.86% was unique to the combined prediction, and 20.54% was shared between them. Together, the unique and shared components of the cognitive engagement and well-being prediction accounted for 23.40% of the variance in observed cognition, of which 87.8% was shared with MRI.

The overlap was almost entirely between-person. The shared between-person component accounted for 20.46% of the total variance in observed cognition, whereas the shared within-person component accounted for only 0.08%. Thus, most of the cognition-related variance captured by the combined cognitive engagement and well-being prediction was also captured by multimodal MRI, with this overlap arising predominantly from differences between participants rather than changes within participants over time.

We also examined the overlap with individual MRI modalities (Figure 5B; Supplementary Table S9). Shared variance was similar for DWI (19.53%) and FC (19.47%), compared with 17.43% for task-fMRI and 17.17% for sMRI. These shared components represented 83.8% and 86.0% of the cognitive variance associated with the combined prediction for DWI and FC, respectively, compared with 76.7% for task-fMRI and 75.8% for sMRI. Across all modalities, the overlap was predominantly between-person, with shared between-person variance ranging from 17.03% to 19.43% of the total variance, compared with only 0.03% to 0.14% within participants.

At the between-person level, the proportion of cognitive variance associated with the combined prediction that was shared with MRI was highest for multimodal MRI (88.3%), followed by FC (86.5%), DWI (84.3%), task-fMRI (77.3%), and sMRI (75.9%). At the within-person level, the relative overlap was highest for sMRI (70.0%), followed by DWI (41.7%), multimodal MRI (36.4%), FC (30.0%), and task-fMRI (15.0%). Despite this variation in relative overlap, the within-person components associated with the cognitive engagement and well-being prediction accounted for only 0.20–0.24% of total cognitive variance across the five MRI models (Figure 5B).

### Age-related overlap between cognitive engagement and well-being prediction and multimodal MRI

We next examined how much of the overlap between the combined cognitive engagement and well-being prediction and multimodal MRI prediction was also shared with age. We extended the joint model by including between-person and within-person components of age and used commonality analysis to partition the variance associated with the three sources.

Age alone accounted for 56.4% of between-person and 8.6% of within-person variance in observed cognitive functioning. After including age in the joint model, both the combined and multimodal MRI predictions remained significantly associated with observed cognition at the between-person level (both p <.001), whereas neither within-person association remained statistically significant (combined prediction: β =.061, SE =.035, p =.083; MRI: β =.080, SE =.053, p =.133; Table 5).

**Table 5.**
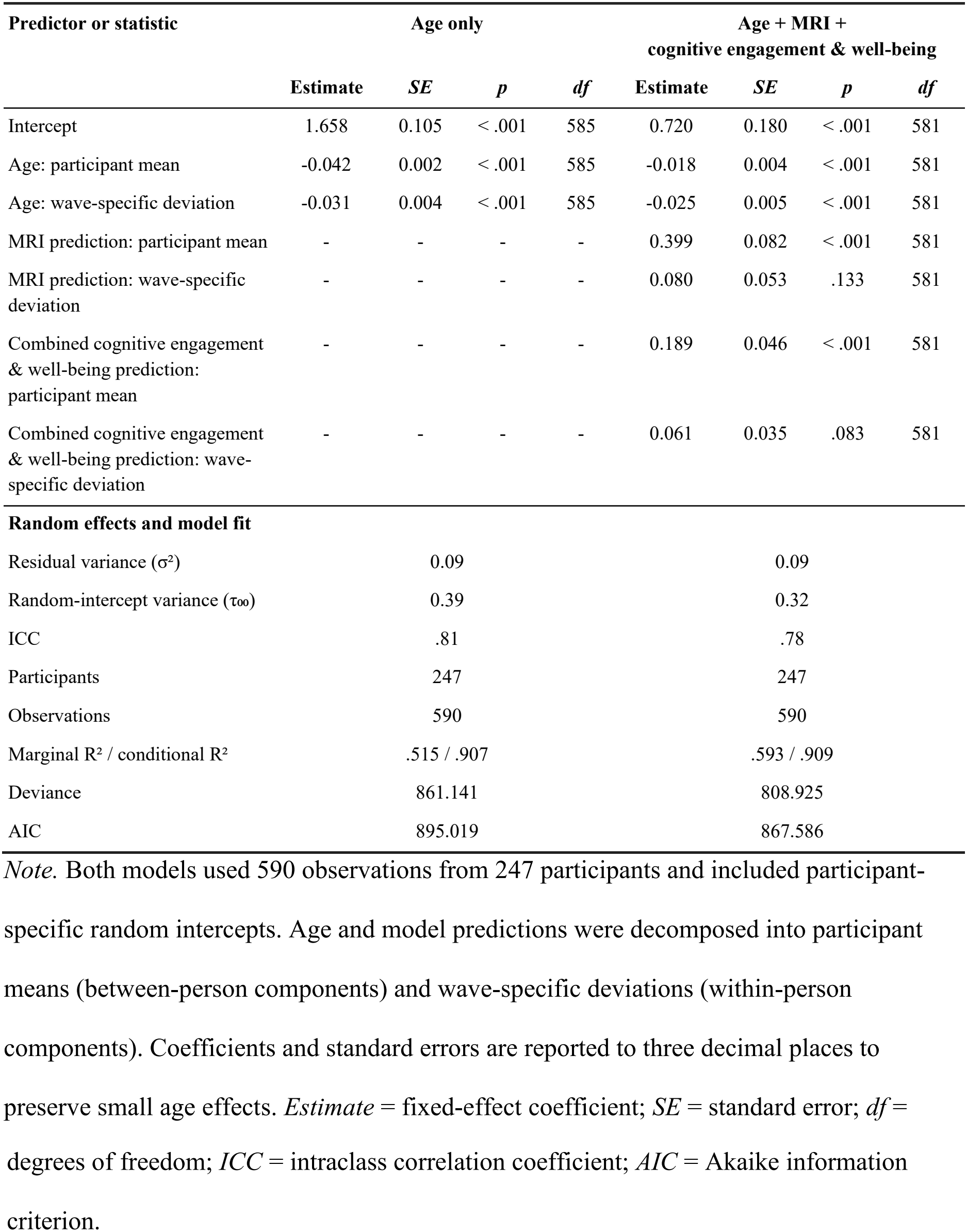
Mixed-effects model estimates for associations of observed cognition with age and predictions from cognitive engagement, well-being, and multimodal MRI.

| **Predictor or statistic** | **Age only** |  |  |  | **Age + MRI +<br>cognitive engagement & well-being** |  |  |  |
|  | **Estimate** | ***SE*** | ***p*** | ***df*** | **Estimate** | ***SE*** | ***p*** | ***df*** |
|---|---|---|---|---|---|---|---|---|
| Intercept | 1.658 | 0.105 | < .001 | 585 | 0.720 | 0.180 | < .001 | 581 |
| Age: participant mean | -0.042 | 0.002 | < .001 | 585 | -0.018 | 0.004 | < .001 | 581 |
| Age: wave-specific deviation | -0.031 | 0.004 | < .001 | 585 | -0.025 | 0.005 | < .001 | 581 |
| MRI prediction: participant mean | - | - | - | - | 0.399 | 0.082 | < .001 | 581 |
| MRI prediction: wave-specific deviation | - | - | - | - | 0.080 | 0.053 | .133 | 581 |
| Combined cognitive engagement & well-being prediction: participant mean | - | - | - | - | 0.189 | 0.046 | < .001 | 581 |
| Combined cognitive engagement & well-being prediction: wave-specific deviation | - | - | - | - | 0.061 | 0.035 | .083 | 581 |
| **Random effects and model fit** |  |  |  |  |  |  |  |  |
| Residual variance (σ<sup>2</sup>) | 0.09 |  |  |  | 0.09 |  |  |  |
| Random-intercept variance (τ<sub>00</sub>) | 0.39 |  |  |  | 0.32 |  |  |  |
| ICC | .81 |  |  |  | .78 |  |  |  |
| Participants | 247 |  |  |  | 247 |  |  |  |
| Observations | 590 |  |  |  | 590 |  |  |  |
| Marginal R<sup>2</sup> / conditional R<sup>2</sup> | .515 / .907 |  |  |  | .593 / .909 |  |  |  |
| Deviance | 861.141 |  |  |  | 808.925 |  |  |  |
| AIC | 895.019 |  |  |  | 867.586 |  |  |  |

*Note.* Both models used 590 observations from 247 participants and included participant-specific random intercepts. Age and model predictions were decomposed into participant means (between-person components) and wave-specific deviations (within-person components). Coefficients and standard errors are reported to three decimal places to preserve small age effects. *Estimate* = fixed-effect coefficient; *SE* = standard error; *df* = degrees of freedom; *ICC* = intraclass correlation coefficient; *AIC* = Akaike information criterion.

The three-way component shared by the combined cognitive engagement and well-being prediction, multimodal MRI, and age accounted for 18.93% of the total variance in observed cognitive functioning (Figure 5A). A further 1.60% was shared by the combined and MRI predictions but not with age. Thus, of the 20.53% of variance shared by the combined and MRI predictions in this model, 92.2% was also shared with age.

The three-way overlap was almost entirely between-person. The between-person component accounted for 18.85% of the total variance in observed cognition, whereas the within-person component accounted for only 0.08%. This indicates that the variance jointly captured by cognitive engagement and well-being, multimodal MRI, and age was concentrated in differences between participants rather than changes within participants over time. After partitioning the shared components, 2.54% of the variance in observed cognition was unique to the combined cognitive engagement and well-being prediction, while 3.65% was unique to multimodal MRI.

We also examined age-related overlap for individual MRI modalities (Figure 5B; Supplementary Table S10). Cognitive variance shared among the prediction based on cognitive engagement and well-being, MRI, and age ranged from 16.69% of total variance for task-fMRI to 18.45% for DWI. Across all MRI predictions, 92.2% to 97.6% of the overlap with cognitive engagement and well-being prediction was also shared with age. As with multimodal MRI, the three-way overlap for individual modalities was predominantly between-person.

## Discussion

We examined how well cognitive engagement and psychological well-being predicted cognition across adulthood, whether prediction reflected between-person differences or within-person variation, and how much associated cognitive information multimodal MRI also captured. The combined prediction reached r =.50 and explained approximately 21% of cognitive variance. Although both between-person and within-person associations were significant (both p <.001), the prediction accounted for considerably more cognitive variance between individuals (27.8%) than within individuals (3.6%). Moreover, 87.8% of the cognitive variance associated with the combined cognitive engagement and psychological well-being prediction was also captured by multimodal MRI, and 92.2% of this overlap was additionally shared with age. These findings establish engagement and well-being as meaningful correlates of cognitive differences, while placing limits on their interpretation as markers of cognitive change or evidence of cognitive protection.

Cognitive engagement was considerably more predictive than psychological well-being alone (r =.48 versus r =.32). Within the constructs measured, cognitive functioning appears more closely related to everyday cognitive demands, cognitive activity, and willingness to engage in effortful thought than to broader evaluations of psychological well-being. Combining both domains nevertheless slightly improved prediction, suggesting that psychological well-being provided additional cognition-relevant information.

Perceived busyness, need for cognition, personal growth, and novel information-processing activities showed the strongest individual associations with observed cognitive functioning. Together, these measures describe a profile of perceived everyday demands, enjoyment of effortful thought, engagement with novel information, and continued personal development. This pattern is consistent with findings linking busyness to better cognitive performance (Festini et al., 2016), need for cognition and diverse cognitive activities to subsequent cognitive outcomes (Baer et al., 2013), cognitively stimulating work to lower dementia risk (Kivimäki et al., 2021), and sustained acquisition of demanding skills to improved episodic memory (Park et al., 2014).

Personal growth was the strongest psychological well-being dimension and one of the strongest measures overall. Personal growth concerns continued development, openness to new experiences, and perceived learning and change over time (Ryff, 2014), placing it conceptually between psychological well-being and cognitive engagement. This is consistent with evidence that it is among the Ryff dimensions most strongly associated with concurrent and prospective cognitive outcomes (Britton et al., 2026; Luo et al., 2026). Aspects of well-being involving active development may therefore be especially relevant to cognition.

The smaller associations for purpose in life and life satisfaction should be interpreted in relation to the outcomes and timescales examined. Purpose in life has been consistently associated with lower dementia risk (Sutin et al., 2021), whereas we examined cognitive functioning. Evidence linking life satisfaction to cognition is less consistent than for purpose and meaning in life (Bell, Singham, Saunders, Buckman, et al., 2022). Hill et al. (2026) found modest between-person and within-person associations between life satisfaction and cognition, with bidirectional associations between successive within-person deviations but no evidence that initial levels predicted long-term change in either construct.

Separating between-person from within-person variation was central to interpreting predictions. The combined model accounted for 27.8% of between-person cognitive variance but only 3.6% of within-person variance. Individuals with cognitive engagement and well-being profiles predictive of higher cognition tended to perform better across assessments. Within individuals, predicted and observed cognitive functioning covaried only modestly over time. This asymmetry indicates that prediction primarily reflects between-person differences rather than sensitivity to within-person cognitive variation.

The significant within-person association indicates that changes in cognitive engagement and well-being covaried with cognitive changes, but does not establish causality. Sustained cognitive engagement may contribute to cognitive functioning, higher cognitive ability may facilitate cognitively demanding activities, or both may reflect shared developmental, socioeconomic, health, and age-related influences. Reciprocal longitudinal associations suggest that psychosocial and cognitive processes may influence one another (Pfund et al., 2025). These findings provide limited support for interpreting cognitive engagement as protective. They establish prediction and covariation but do not show that increasing cognitive engagement or well-being would prevent cognitive decline.

Commonality analysis showed that multimodal MRI captured 87.8% of the cognitive variance associated with the combined cognitive engagement and psychological well-being prediction. This provides a quantitative link between psychosocial, behavioural, and neurobiological perspectives on cognition and extends previous evidence of overlap between MRI-derived cognition, mental health, and lifestyle characteristics (Buianova et al., 2026; DeJong et al., 2024; Wang et al., 2025). Structural MRI showed the smallest relative overlap with cognitive engagement and well-being prediction between individuals (75.9%) but the largest within individuals (70.0%, compared with 15–42% for the other MRI predictions). Although this shared component accounted for only 0.14% of total cognitive variance, it represented 70% of the variance associated with the within-person component of the cognitive engagement and well-being prediction. The small absolute contribution should be considered alongside limited within-person variation in observed cognition in the DLBS (12% of total variance in our previous study; ICC =.88; Konopkina et al., 2026).

Accounting for age clarified this overlap. Of the cognitive variance shared between the two predictions, 92.2% was also shared with age. The three-way component accounted for 18.93% of total cognitive variance, compared with 1.60% shared exclusively between the two predictions. The three-way overlap was almost entirely between-person, indicating that its contribution to total cognitive variance primarily reflected age-related differences across individuals. The UK Biobank analysis found extensive overlap between cognition-related variation captured by body physiology and multimodal MRI, with brain and body measures also sharing substantial age-associated cognitive variance (Buianova & Pat, 2026).

Several limitations warrant consideration. The DLBS comprises relatively healthy and highly educated US adults, which may limit generalisability. Participants contributed at most three assessments over ten years, and cognition showed relatively modest within-person variation. The small within-person effects may therefore partly reflect limited longitudinal signal. The models were optimised for overall cognitive prediction rather than specifically for change and may consequently have been driven by the dominant between-person variation.

Taken together, cognitive engagement and psychological well-being meaningfully predicted cognitive functioning, with cognitive engagement the stronger predictor. However, most predictive information reflected stable between-person differences rather than within-person cognitive change. Multimodal MRI captured most of the cognitive variance associated with these measures jointly, and this overlap was largely shared with age. Comprehensive neuroimaging markers may therefore reflect a broad component of cognitive differences associated with the behavioural, psychological, developmental, and environmental contexts in which these differences emerge.

## Author Contributions

**Kseniia Konopkina:** Conceptualization, Methodology, Software, Formal analysis, Investigation, Data curation, Validation, Visualization, Writing – original draft, Writing – review & editing.

**Narun Pat:** Conceptualization, Methodology, Supervision, Funding acquisition, Writing – review & editing.

## Research Transparency Statement

### General disclosures

#### Artificial intelligence

ChatGPT (OpenAI) was used to assist with proofreading and checking the analysis code. No other artificial intelligence assisted technologies were used in this research or the creation of this article.

#### Ethics

This research did not require ethics approval because this study involved secondary analysis of publicly available data from the Dallas Lifespan Brain Study. The original study received ethical approval from the Institutional Review Board of the University of Texas Southwestern Medical Center (IRB nos. STU 072010-112, 072010-219, and 092015-003). No separate institutional ethical approval was required for the present study.

### Study 1 disclosures

#### Preregistration

No aspects of this study were preregistered.

#### Materials

The measures and study procedures are documented in Park et al. (2025; https://doi.org/10.1038/s41597-025-04847-7). Details of the measures used in the present study are provided in Supplementary Table S2.

#### Data

The original data are publicly available through OpenNeuro (https://doi.org/10.18112/openneuro.ds004856.v1.0.2).

#### Analysis scripts

All analysis scripts are publicly available (https://github.com/HAM-lab-Otago-University/CognitiveEngagement_PsychologicalWellBeing).

## Acknowledgement

We acknowledge the contribution of data from the Dallas Lifespan Brain Study (Park et al., 2025).

